# MOLA and bl-toolkit: an integrated human-in-the-loop system for efficient labelling of multimodal animal bio-logging data

**DOI:** 10.64898/2026.12.09.772408

**Authors:** Ryoma Otsuka, Tsuneari Kuroiwa, Kosho Katayama, Noriko Katsu, Kazunori Yamada, Michiko Okubo, Takashi Yamamoto, Ken Yoda, Takuya Maekawa

**Affiliations:** Graduate School of Information Science and Technology, The University of Osaka, Suita, Osaka 565-0871, Japan; Graduate School of Environmental Studies, Nagoya University, Nagoya, Aichi 464-8601, Japan; Graduate School of Human Sciences, The University of Osaka, Suita, Osaka 565-0871, Japan; Department of Northern Biosphere Agriculture, Tokyo University of Agriculture, Hokkaido, Abashiri 099-2493, Japan; Department of Animal Science and Biotechnology, School of Veterinary Medicine, Azabu University, Kanagawa, Sagamihara 252-5201, Japan

**Keywords:** accelerometer, animal behaviour, behaviour annotation, bio-logging, human-in-the-loop, machine learning, multimodal, video

## Abstract

Classifying animal behaviour from bio-logger data using supervised machine learning is increasingly common in movement and behavioural ecology, but its performance depends critically on the availability of high-quality labelled data. Manual annotation of synchronised video and sensor data is time-consuming, and rare but ecologically important behaviours may be poorly represented. Efficient production of reliable behavioural labels therefore remains a major bottleneck.

We present MOLA (Multimodal Observation and Labelling Application) and bl-toolkit, an open-source system for annotating multimodal bio-logging data. MOLA provides a labeller-centred interface in which video, sensor data, behavioural labels, and GPS are synchronised on a shared timeline, with support for multiple cameras. It also supports efficient and flexible label editing and navigation of long recordings, reducing friction during extended annotation sessions. Example datasets from streaked shearwaters and a Hokkaido sika deer showcase MOLA’s multimodal and multi-camera annotation capabilities. A key feature of the system is an iterative human-in-the-loop (HITL) workflow in which bl-toolkit acts as the computational backend and accumulated labels are repeatedly used to support subsequent annotation.

Within this HITL workflow, three complementary annotation-support functions use existing labels to support the labeller. Prediction assist trains a behaviour classifier from the accumulated labels and returns its predictions that can be viewed, copied, or edited during subsequent annotation. Candidate retrieval uses labelled examples of a target behaviour to rank similar unlabelled segments, helping locate rare behaviours. Consistency alerts use patterns learned from the labelled data to prioritise potentially inconsistent labels for review. We evaluated these functions using retrospective simulations on a Japanese macaque dataset.

Prediction assist achieved high accuracy for several common or easy behaviours even with a small initial set of labels. As additional labels accumulated, macro-F1 increased, indicating improved prediction for at least some rarer or more difficult behaviours. Candidate retrieval successfully prioritised several rare behaviours, while consistency alerts recovered many deliberately introduced label errors under favourable conditions. These results show how accumulated labels can be iteratively reused to support prediction, targeted retrieval, and quality control as annotation progresses, providing a practical framework for constructing high-quality behavioural datasets from complex bio-logging data.

**Data and Code Availability:** The source code will be made publicly available upon acceptance. The example datasets and the MOLA executable are archived on Zenodo: https://doi.org/10.5281/zenodo.24179222.

## 1. Introduction

Quantifying the behaviour of free-ranging animals underpins much of movement and behavioural ecology, but direct observation is rarely possible for diving or wide-ranging species. Bio-loggers now record behaviour at high resolution across many channels—inertial measurement units, magnetometers, depth, audio, GPS, and animal-borne video (Yoda, 2019; Watanabe & Papastamatiou, 2023). Supervised machine learning (ML), including deep learning, is commonly used to classify behaviour from these signals (Jeantet et al., 2026). Its performance depends on the modelling approach, but also critically on the quantity and quality of labelled data (Jeantet et al., 2026), including accurate and consistent labels with well-defined behaviour boundaries.

Ground truth often comes from external or animal-borne video aligned with sensor streams (Pagano et al., 2017; Otsuka et al., 2024). Creating high-quality labelled datasets using such ground truth video is costly for three compounding reasons. First, volume: an expert must label sensor data and video, yet bio-loggers yield days to weeks (or more) of continuous (or in bursts), multi-channel data, and manual annotation is highly time-consuming. Second, class imbalance: a recording is frequently dominated by common behaviours (e.g., resting, walking, and flying), while the rare but ecologically important ones (e.g., foraging, social interaction, and anti-predator responses) may be scarce and scattered, providing fewer training examples and making them more difficult for classifiers to learn. Third, annotation quality: manual labelling of large datasets can introduce inconsistent class assignments or behaviour boundaries. This annotation burden is therefore a major bottleneck in supervised ML studies using bio-logging data. The challenge is to obtain sufficient high-quality labelled data efficiently.

Existing tools only partly close this gap. Software for behavioural observation and event coding, such as BORIS (Friard & Gamba, 2016), focuses primarily on annotating behaviours from video and audio rather than synchronised multi-channel bio-logger time series. More recently, VANTAGE (Schoombie et al., 2025) brought concurrent video and time-series visualisation, temporal synchronisation, and behavioural annotation to bio-logging, together with optional machine-learning functionality. AI-assisted behavioural annotation has also begun to appear in ecology; for example, BEHAVE uses animal detections to accelerate behavioural coding of video (Elhorst et al., 2025). More broadly, model-assisted annotation is increasingly used in computer-vision labelling platforms (e.g., Roboflow; Dwyer et al., 2026) and camera-trap studies (Norouzzadeh et al., 2021). However, to the best of our knowledge, no existing tool integrates multimodal bio-logger time series with an iterative human-in-the-loop (HITL) workflow in which a classifier or algorithm is repeatedly updated using annotated data and its predictions are fed back to support subsequent annotation, targeted retrieval, and label-quality control.

MOLA (Multimodal Observation and Labelling Application) and bl-toolkit address this gap by integrating such an iterative HITL workflow with rich multimodality—including multiple cameras, sensor streams, and spatial GPS context—and labeller-centred ergonomics (Figure 1). Together, they form an open-source system designed to facilitate the production of high-quality behavioural labels. MOLA provides a labeller-centred environment for synchronised visualisation and annotation of multimodal bio-logging data, while bl-toolkit provides the computational backend for the iterative HITL workflow, including preprocessing, feature extraction, model training and prediction, candidate retrieval, and consistency checking. We evaluate these annotation-support functions quantitatively on a Japanese macaque (*Macaca fuscata*) dataset using retrospective simulation experiments, and provide a public demonstration subset to allow users to explore these functions in MOLA and bl-toolkit. We also provide a streaked shearwater (*Calonectris leucomelas*) dataset to demonstrate synchronised video, GPS, accelerometry, and depth visualisation, and a Hokkaido sika deer (*Cervus nippon yesoensis*) dataset to demonstrate multi-camera support.

**Figure 1.**
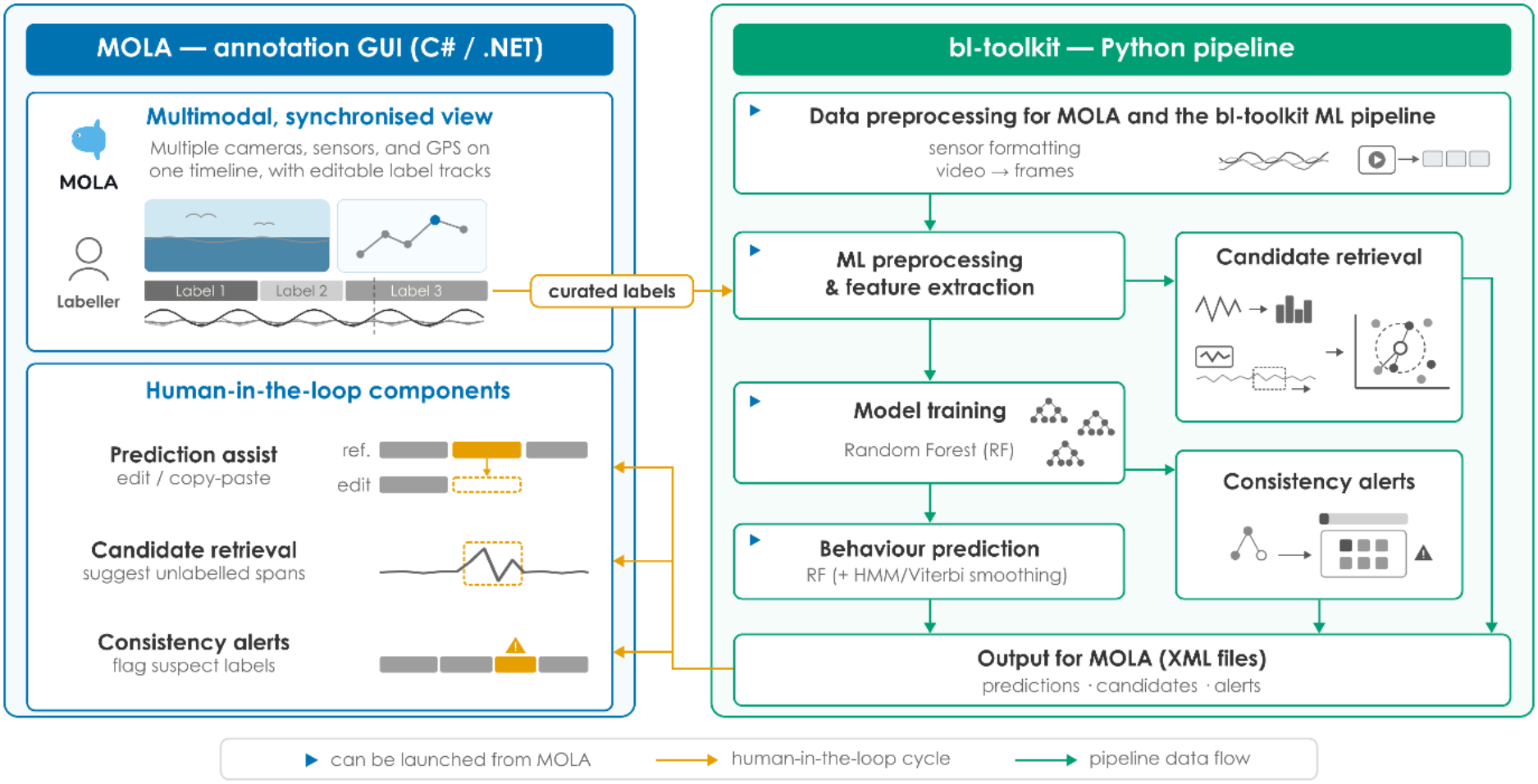
Overview of MOLA, bl-toolkit, and their human-in-the-loop workflow. MOLA (left) provides synchronised multimodal annotation and three annotation-support components: prediction assist, candidate retrieval, and consistency alerts. bl-toolkit (right) performs the ML pipeline and returns predictions, candidates, and alerts to MOLA as XML overlays, closing the iterative labelling loop.

## 2. The MOLA and bl-toolkit system

MOLA is a lightweight annotation GUI, written in C#/.NET and distributed as a self-contained Windows executable that runs without installation. It provides a synchronised, multimodal view of bio-logging data: sensor channels (e.g., tri-axial acceleration and depth) and label tracks are displayed as horizontal lanes along a shared timeline, with the video panes and an interactive GPS map above them (Figure 2; Videos S1 and S2). The GPS pane can alternatively be replaced by a second video pane, enabling synchronised playback of two video streams (Figure 3; Video S3). All modalities remain synchronised: as the labeller moves the cursor along the timeline, the corresponding video frame and GPS position update immediately. During video playback, a vertical cursor line moves across the label and sensor panes in synchrony with the video and the position shown on the GPS track (Video S1). Video is stored as pre-extracted frames, allowing rapid seeking to any time point, and footage can be inspected using variable-speed and frame-by-frame playback and brightness adjustment. Labels are drawn and adjusted directly on the label tracks and saved in XML format, together with their start and end times and optional comments. Label start and end times are stored at 1-ms resolution, independently of the sampling rate of the sensor data, allowing labels to be matched flexibly to different data streams by timestamp.

**Figure 2.**
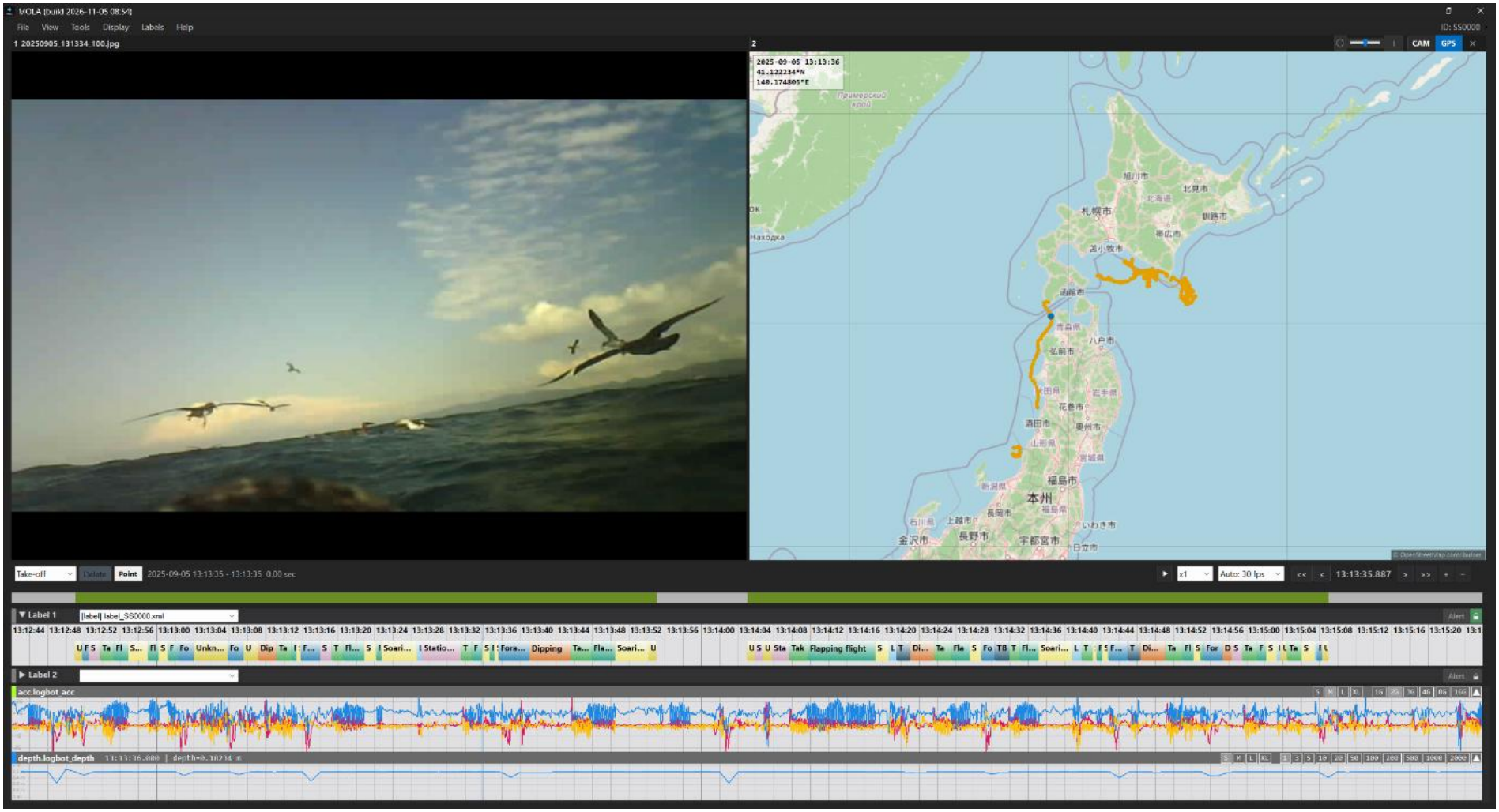
MOLA’s multimodal annotation interface. A streaked shearwater deployment: a bird-borne camera image (top left) and GPS track (top right) are synchronised with tri-axial acceleration and depth data (bottom). Behaviour spans are labelled directly on the shared time axis (label track). MOLA is species- and sensor-agnostic; the shearwater deployment is shown here because it exercises the above four data modalities simultaneously. See also Videos S1 and S2.

**Figure 3.**
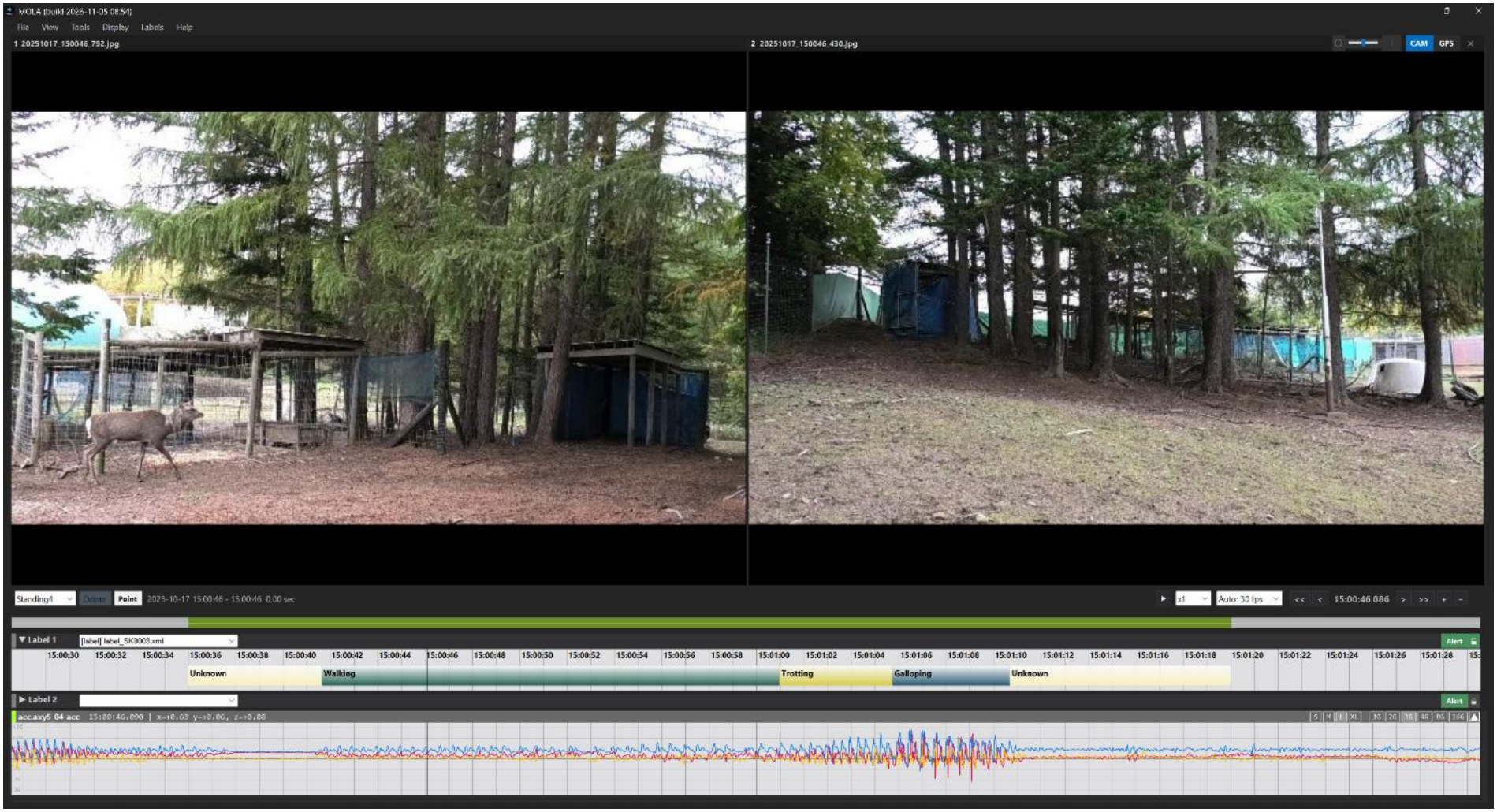
MOLA’s multi-camera video view used to label behaviours in the Hokkaido sika deer dataset. See also Video S3.

MOLA was refined through repeated feedback from experienced labellers in our research group, building on more than 10 years of behavioural annotation experience. Their practical feedback was incorporated throughout development to refine the interface and annotation workflow. Long recordings can be navigated using smooth zooming and panning, allowing the labeller to inspect short intervals in detail or zoom out to view the recording as a whole. Specific time points can be accessed directly from the GPS track or label list, or through a calendar view showing the availability of video, sensor, and label data by day and time. MOLA supports efficient label creation and editing through behaviour selection from a right-click menu or behaviour-specific shortcut keys, multi-label selection, copy-paste, drag-based repositioning, adjustment of boundaries between adjacent labels, edge snapping, and undo/redo (Video S2). It also supports in-app ethogram editing, on-demand video-frame extraction, per-segment camera time synchronisation, and project switching across subjects and deployments. A complete description of these functions is provided in the user manual.

Computationally intensive processing is handled by bl-toolkit, an open, configuration-driven Python pipeline for signal preprocessing, feature extraction, model training, prediction, candidate retrieval, and consistency checking. Configuration files are specified in YAML, and the pipeline is operated through command-line scripts. MOLA reads prediction, candidate, and alert XML files generated by bl-toolkit and can trigger selected bl-toolkit functions directly from the GUI, reducing the need to switch between the annotation interface and command-line tools.

## 3. HITL workflow

MOLA and bl-toolkit support an iterative human-in-the-loop workflow in which the labels accumulated during annotation are used to provide computational assistance for subsequent annotation. MOLA provides three annotation-support functions: prediction assist, candidate retrieval, and consistency alerts. These functions use the available labels in different ways, as described below.

First, prediction assist uses the currently available labels to train a behaviour-classification model and returns its predictions for unlabelled data as reference labels (Figure 4; Video S4). This allows labellers to use model predictions as a starting point, correcting them where necessary rather than annotating unlabelled data entirely from scratch. Acceleration data are segmented into one-second windows, from which 185 features are extracted, including descriptive statistics, posture-related features, and frequency-domain features. A Random Forest classifier is trained to predict a behaviour label for each window and applied to the full dataset, including unlabelled data. Default hyperparameters are used unless the user opts to select them through cross-validation (Appendix S1). Predictions can optionally be temporally smoothed using hidden Markov model (HMM)-based Viterbi decoding (Appendix S2). Random Forest was selected as the default classifier because it is computationally efficient and does not require GPU acceleration, making it well suited to repeated training and prediction within the iterative workflow. MOLA can display two label tracks simultaneously, allowing predicted labels to be viewed alongside an annotation track. Predicted labels can be edited directly, or copied to the annotation track and then modified. Prediction confidence is also displayed, and predictions with low confidence or insufficient video coverage can be excluded and saved as a filtered label set.

**Figure 4.**
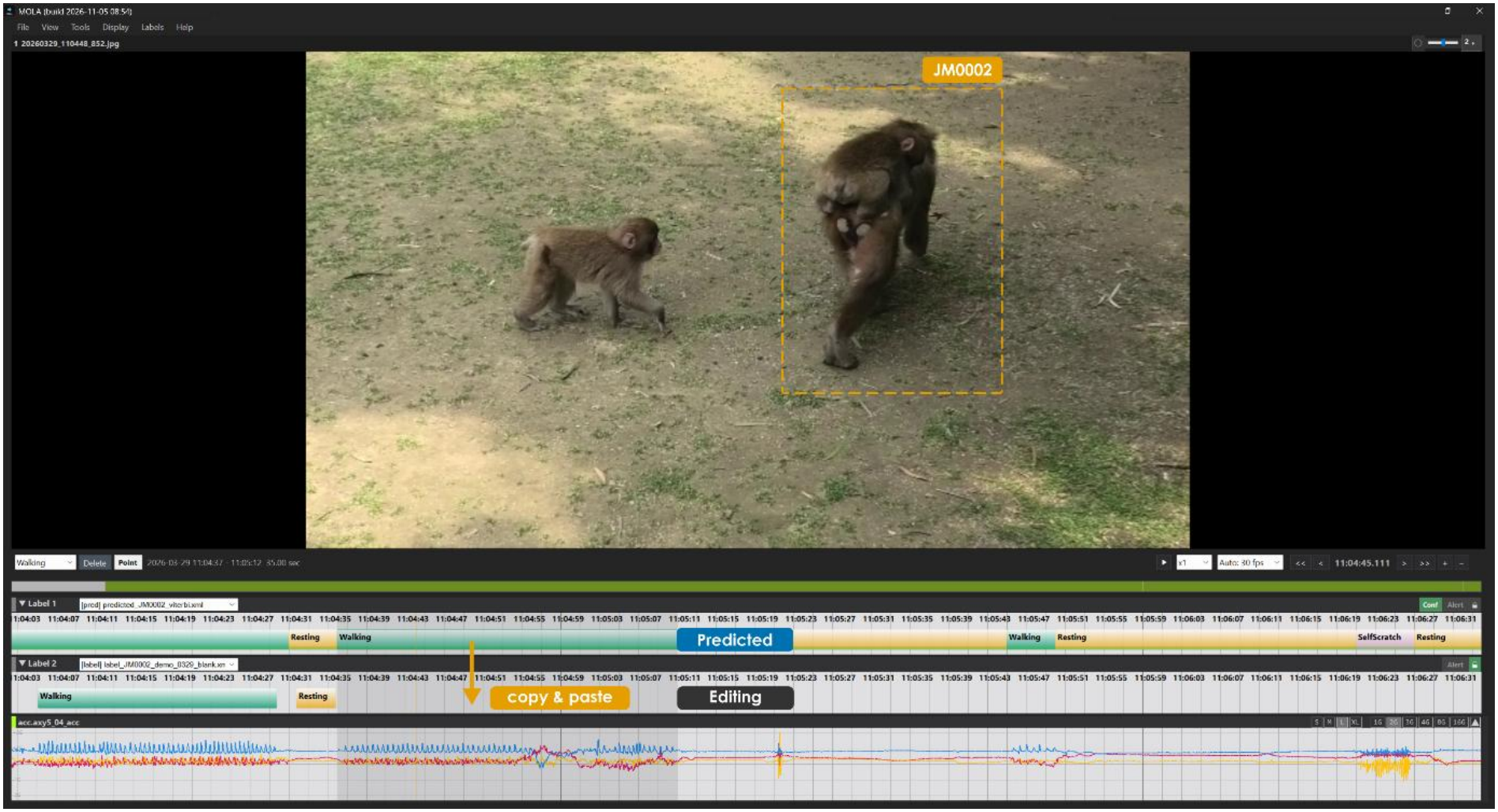
MOLA’s prediction assist function. A Japanese macaque example: model predictions (upper track, predicted labels) are overlaid on the synchronised video and acceleration; the annotator copies the correct predicted spans into their own track (lower track, editing labels) and edits only where needed, rather than labelling from scratch. See also Video S4.

Second, candidate retrieval is designed to help labellers find additional examples of rare, under-represented, or short-duration behaviours (Figure 5). The candidate retrieval panel ranks unlabelled spans according to their similarity to labelled examples of a target behaviour using feature- and waveform-based retrieval methods. The labeller can jump directly to highly ranked candidates for inspection and annotation. Feature-based ranking measures similarity to labelled examples of the target behaviour in standardised feature space, whereas waveform-based ranking compares acceleration-magnitude patterns with a representative medoid template. The two rankings are combined using reciprocal-rank fusion (Appendix S3). Third, consistency alerts are designed to help labellers identify potentially inconsistent labels for review (Figure 6). For each labelled window, an agreement ratio is calculated from its Random Forest leaf-neighbours, defined as windows sharing leaf nodes across the trees. Windows with low agreement are flagged for review, and the most strongly supported alternative label is shown as a suggested correction. A separate raw-sample purity measure helps distinguish potential label-quality errors from windows spanning behavioural boundaries (Appendix S4). These alerts may identify not only annotation errors but also cases in which behaviour definitions require refinement.

**Figure 5.**
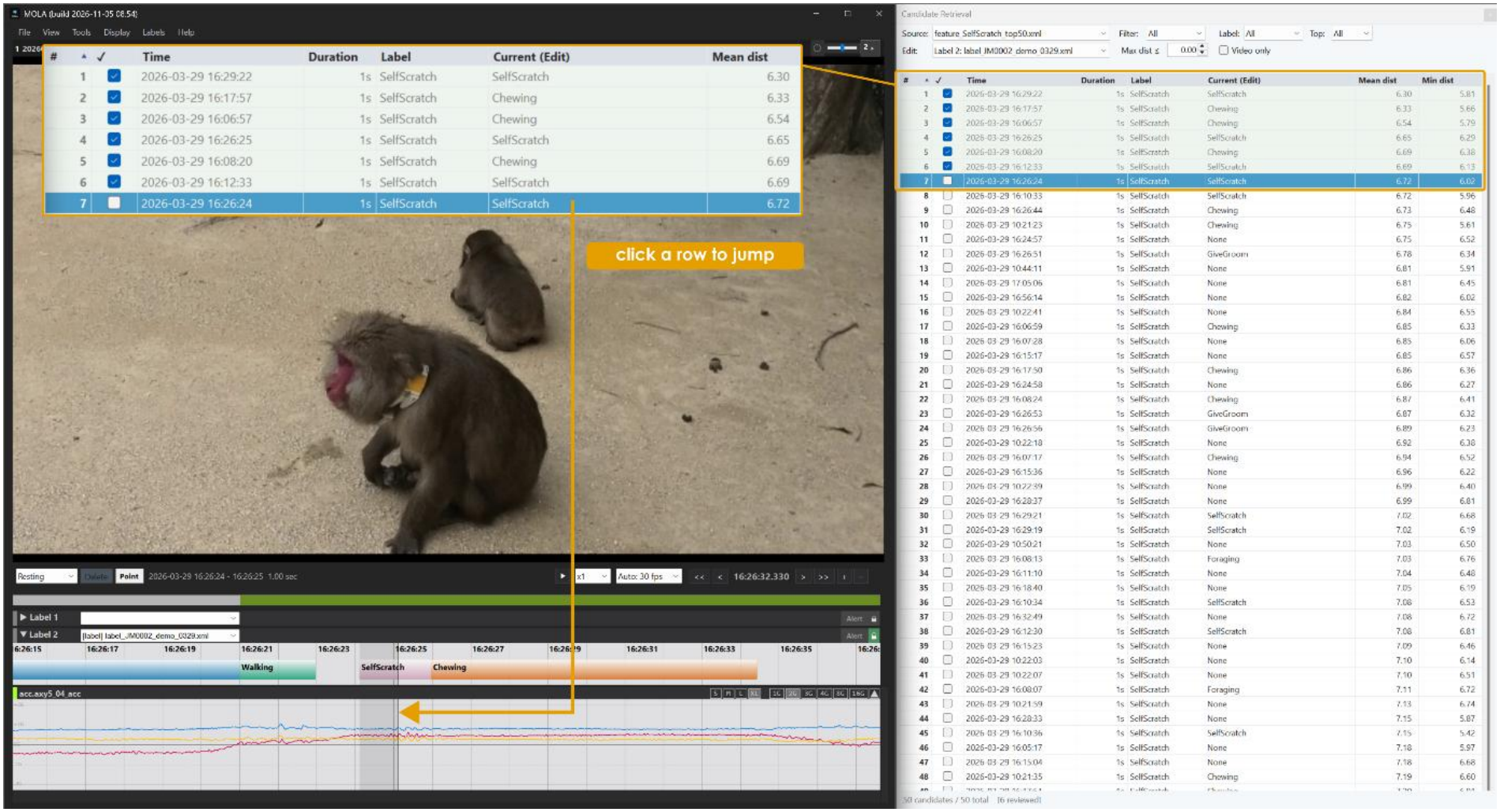
MOLA’s candidate retrieval panel. A Japanese macaque example: candidate windows for a target behaviour (here self-scratching) are ranked by similarity to a few examples; clicking a row in the list jumps to that window, so the annotator can quickly find and confirm further instances. In this demonstration the candidates fall within an already-labelled period, so the candidate’s current label is shown for reference; the ranking uses exemplars of the target behaviour, not these labels. The inset magnifies the top of the ranked list.

**Figure 6.**
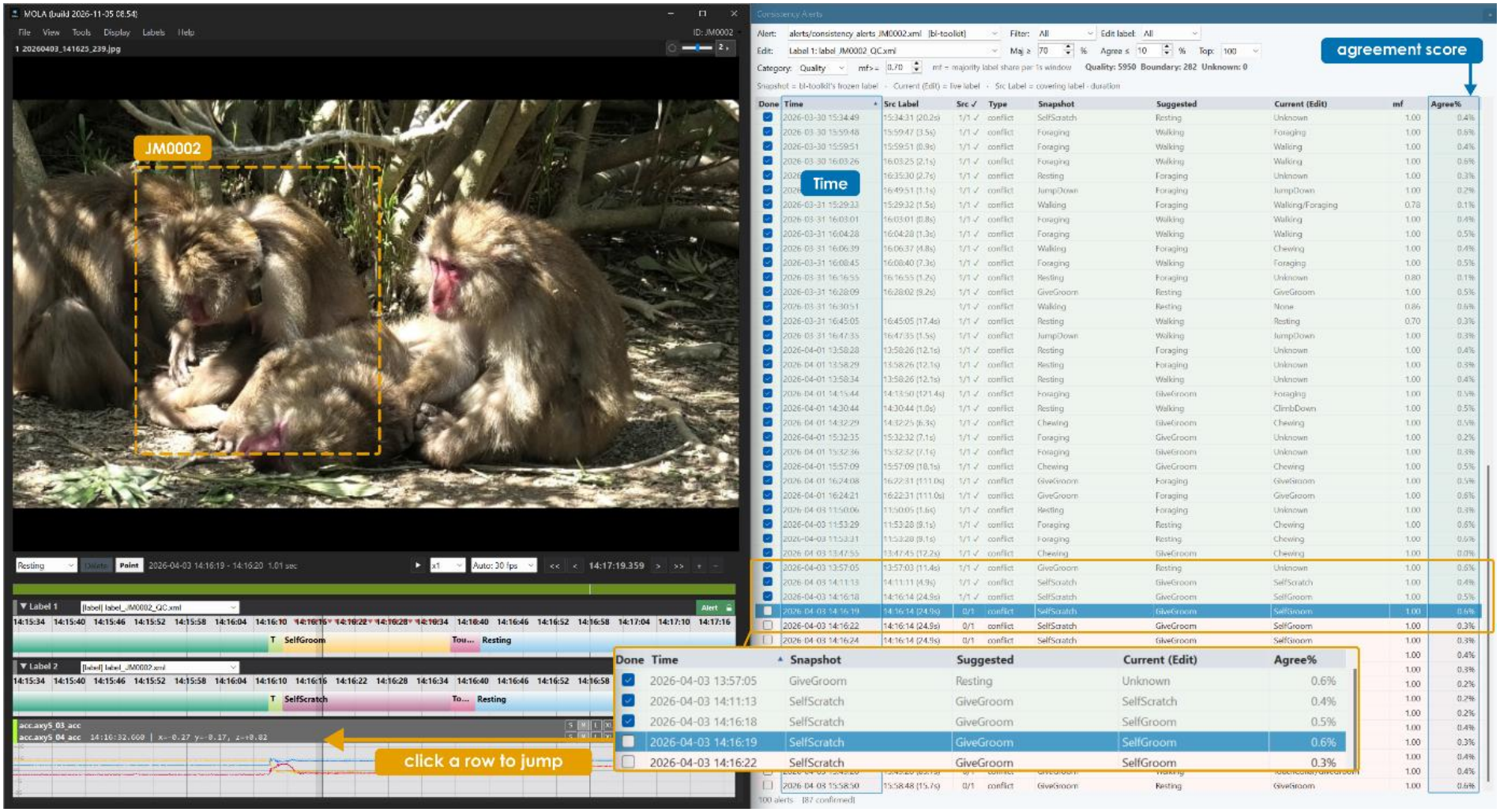
MOLA’s consistency alerts panel. A Japanese macaque example: windows whose assigned label disagrees with a model-based expectation (computed in bl-toolkit) are flagged with a suggested alternative and can be sorted by agreement score or by time; clicking a row jumps to that window, so the annotator can review and correct likely labelling errors.

These methods are modular rather than fixed components of MOLA. Alternative models implemented in bl-toolkit, as well as outputs generated by external tools, can be presented through the same interface. MOLA therefore separates the interactive annotation environment from the underlying computational methods, allowing the modelling components to be replaced or extended without changing the annotation workflow.

## 4. Case study

Further details on data collection, logger deployment, and ethical approval for all three datasets are provided in Appendix S5.

### 4-1. Datasets

#### Japanese macaque dataset

We used video and tri-axial acceleration data from two Japanese macaques (*Macaca fuscata*) to evaluate MOLA’s annotation-support functions. Most analyses used a ten-behaviour dataset from a captive male (JM0001; 25 Hz), while data from a free-ranging female (JM0002; recorded at 50 Hz and downsampled to 25 Hz) were additionally used to evaluate cross-individual prediction. The public demonstration subset, from JM0002, contains approximately 3.8 min of video and 16 min of 50-Hz acceleration.

#### Streaked shearwater dataset

We used data from two streaked shearwaters (*Calonectris leucomelas*) to demonstrate MOLA’s multimodal view, combining video, GPS, 25-Hz accelerometry, and 1-Hz depth data (Figure 2). The public demo dataset contains approximately 10 min of video and 35 min of sensor data.

#### Sika deer dataset

We used data from one Hokkaido sika deer (*Cervus nippon yesoensis*; captive-born male, born in 2011) to demonstrate synchronised multi-camera support. The public demo dataset contains approximately 94 s of simultaneous video from two cameras and 8 min of accelerometer data.

### 4-2. Evaluation

We evaluated MOLA’s three annotation-support functions using retrospective simulations on the macaque dataset; full methods and results are provided in Appendix S6. Prediction assist became increasingly effective as labelled data accumulated, with a time acceptance rate—the proportion of predicted time that could be accepted without label correction—of 0.74 after only 10% of the recording had been labelled. Several common behaviours were predicted relatively well even with limited labelled data, while macro-F1 increased as additional labels accumulated, indicating improved prediction for at least some rarer or more difficult behaviours. A model trained on one individual transferred less successfully to another individual, but prediction performance improved as labels from the target individual accumulated. These results for prediction assist are presented in Figures S1–S6. Candidate retrieval successfully prioritised several rare behaviours. With a 10% seed, for example, the fused top-50 candidates reached 98% precision for JumpUp and 58% for JumpDown, although performance varied among behaviours and was weakest for the rarest behaviours, which provide few examples to seed the search and few instances to recover (Figures S7–S8). Consistency alerts also identified many deliberately introduced errors: reviewing the top 100 flagged locations recovered approximately half to nearly all of the injected errors when the behaviours involved were well separated by the classifier, but substantially fewer when the classifier itself tended to confuse those behaviours.

Errors between behaviours that the classifier itself confused remained more difficult to detect (Figures S9–S10). These results demonstrate complementary benefits of prediction assist, candidate retrieval, and consistency alerts, while highlighting the limitations of computational assistance for difficult or poorly represented behaviours.

## 5. Limitations and future directions

The current implementation has several limitations. First, MOLA is currently available only for Windows, whereas bl-toolkit is cross-platform; users of other operating systems therefore require access to a Windows machine or virtual machine for annotation. Cross-platform support for MOLA is a potential direction for future development. MOLA also uses pre-extracted video frames to enable rapid seeking and currently does not support direct video playback with audio or audio-waveform visualisation.

The quantitative evaluation was limited to two Japanese macaques. Within-individual simulations showed that prediction performance improved as labels accumulated, but generalisation across individuals, environments, and taxa remains uncertain and requires broader evaluation.

Finally, the current annotation-support methods themselves can be improved. More accurate yet computationally lightweight retrieval or active-learning methods may better prioritise informative or rare-behaviour candidates while remaining suitable for iterative annotation. Candidate retrieval is especially challenging for extremely rare behaviours because both labelled examples and true instances in the dataset are scarce. Consistency alerts are intended to prioritise labels for review rather than detect every error and are less effective when the underlying classifier itself confuses the relevant behaviours. Improving alert ranking and precision therefore remain important directions for future development.

## 6. Conclusion

MOLA provides a labeller-centred environment for synchronised visualisation and annotation of multimodal bio-logging data, while bl-toolkit enables the iterative human-in-the-loop workflow through computational support for annotation. Together, they integrate multimodal context with annotation-support functions in a single workflow. Our retrospective evaluations show how these functions can support different stages of behavioural labelling, while also revealing limitations for rare, difficult, or poorly transferable behaviours. By separating the annotation interface from the underlying machine-learning methods, MOLA can accommodate alternative models and analysis pipelines. We expect this combination of multimodal context, iterative annotation support, and practical annotation ergonomics to facilitate more efficient construction of high-quality behavioural datasets from complex bio-logging data.

## Supporting information

Appendix S1. Hyperparameter tuning in the HITL workflow Appendix S2. HMM/Viterbi smoothing

Appendix S3. Candidate retrieval- Feature-based candidate ranking Appendix S4. Agreement ratio for consistency alerts

Appendix S5. Detailed dataset information- Japanese macaque dataset Appendix S6. Detailed evaluation of the HITL workflow Supplementary Figures

## Acknowledgements

This work was supported by JSPS KAKENHI (Grant Numbers JP21H05293; JP21H05294; JP21H05299; JP26H02389), JST CREST Grant Number JPMJCR23P2, and JST BOOST Program Japan Grant Number JPMJBY24B3. We are grateful to Takeshi Nishimura, Tetsuya Shitara, Yu Kaigaishi, Nagai Ryosuke and staff members at Awajishima Monkey Center for data collection from Japanese macaques. We thank Sota Inoue, Shiho Koyama, Wataru Takeda, Miyu Kondo, Taichi Hamuro, and the people of Awashima for their help in collecting data from streaked shearwaters. We thank Yoichi Aoki and Hiroyuki Suetaka for designing the hardware and developing the loggers, and AquaSound Inc. (Kobe, Japan) for waterproofing them. We are indebted to Kousaku Souma and Yoshiyuki Nakamori for their help during data collection from Hokkaido sika deer. We also thank Kana Yasuda, Asuka Morimoto, and Hyo Suzuki for testing MOLA as labellers and for their valuable bug reports and feedback, which contributed substantially to improving the application. During the preparation of this work, the authors used ChatGPT (OpenAI; multiple versions, 2026) and Claude (Anthropic; multiple versions, 2026) for coding assistance, implementation support, and brainstorming during the development of MOLA and bl-toolkit. These tools were also used to assist with simulation experiments, data analysis, and figure generation. Generative AI was used as a discussion and ideation aid for aspects of software design, but all methodological choices, analytical decisions, interpretations, and final implementation decisions were made by the authors. The authors reviewed, edited, and tested AI-assisted code as appropriate and take full responsibility for the manuscript, associated code, and scientific content.

## Author contributions

Ryoma Otsuka conceived the ideas and designed the methodology, and developed and implemented the software (MOLA and bl-toolkit), with advice on application development from Takuya Maekawa; Ryoma Otsuka, Tsuneari Kuroiwa, Kosho Katayama, Noriko Katsu, Kazunori Yamada, Michiko Okubo, Takashi Yamamoto, and Ken Yoda collected the data; Ryoma Otsuka curated and analysed the data; Ryoma Otsuka, Ken Yoda, and Takuya Maekawa acquired funding; Ryoma Otsuka led the writing of the manuscript; Takuya Maekawa supervised the work of Ryoma Otsuka. All authors contributed critically to the drafts and gave final approval for publication.

