## Supporting Information for "MOLA and bl-toolkit: an integrated human-in-the-loop system for efficient labelling of multimodal animal bio-logging data"

✉ Corresponding author: Ryoma Otsuka (ryoma.otsuka87@gmail.com)

Last updated: December 9, 2026

### Appendix S1. Hyperparameter tuning in the HITL workflow

As the standard machine-learning model used in the MOLA workflow, we chose Random Forest with default hyperparameters. Although hyperparameter tuning can improve predictive performance at each iteration of the HITL loop, Random Forest generally provides reasonable performance without extensive tuning. We therefore considered that the computational and operational cost of performing hyperparameter tuning at every iteration would often outweigh the expected gain in performance. For all experiments reported in this study, Random Forest hyperparameters were fixed at their default values throughout, including our retrospective simulation of the HITL workflow.

Nevertheless, hyperparameter tuning may be useful in some cases, and bl-toolkit provides this option. For example, tuning may be worthwhile when prediction performance for a particular behaviour of interest is strongly affected by the choice of hyperparameters. In such cases, users can perform hyperparameter tuning using either leave-one-individual-out or leave-one-day-out cross-validation. A final model is then retrained using the selected hyperparameters and applied to generate predictions for the full dataset.

An important caveat is that cross-validation results used for hyperparameter selection should be interpreted with caution. When the objective is to obtain an unbiased estimate of model performance on unseen individuals or datasets, hyperparameter tuning should generally be performed within a nested cross-validation framework [2]. The optional grid-search procedure implemented in bl-toolkit uses non-nested cross-validation. This reflects the primary purpose of MOLA and bl-toolkit: to support the efficient construction of high-quality labelled datasets through a human-in-the-loop workflow, rather than to obtain and report an unbiased estimate of the generalisation performance of a final predictive model.

Depending on the application, predictions may be applied either to individuals not represented in the training data or to unlabelled data from individuals already represented in the training data. In the latter case, individual-specific patterns learned from the labelled data may potentially improve prediction quality and labelling efficiency, although such improvements should not be interpreted as evidence of improved generalisation to unseen individuals. Researchers wishing to estimate and report generalisation performance should therefore use an appropriate independent test set or nested cross-validation framework.

### Appendix S2. HMM/Viterbi smoothing

Users can choose whether to apply HMM/Viterbi temporal smoothing to the predictions. The benefits and limitations of HMM/Viterbi smoothing are evaluated in Appendix S6. Random Forest class posterior probabilities are used as HMM emission probabilities (a pragmatic approximation, because these are posterior probabilities rather than true emission likelihoods). The transition matrix is estimated from the labelled sequences with Laplace smoothing,

$$A_{ij} = \frac{c_{ij} + \alpha}{\sum_k (c_{ik} + \alpha)}, \qquad \alpha = 10^{-3}, \tag{1}$$

where $c_{ij}$ is the number of observed $i \to j$ transitions within contiguous segments, and the initial distribution $\pi$ is estimated from segment-start counts. The most likely state path is decoded independently within each contiguous time segment (never across a recording gap):

$$\delta_1(j) = \log \pi_j + \log p_1(j), \tag{2}$$

$$\delta_t(j) = \log p_t(j) + \max_i \left[\delta_{t-1}(i) + \log A_{ij}\right], \tag{3}$$

$$\hat{s}_{1:T} = \arg\max_{s_{1:T}} \left( \log \pi_{s_1} + \sum_{t=2}^{T} \log A_{s_{t-1}s_t} + \sum_{t=1}^{T} \log p_t(s_t) \right). \tag{4}$$

### Appendix S3. Candidate retrieval

#### Feature-based candidate ranking

Each window's 185 features are standardised using training statistics, $z = (x - \mu_{\text{train}})/\sigma_{\text{train}}$. For a target behaviour $c$ with labelled exemplar set $E_c$ (using only labelled examples of class $c$; no examples from other classes are used), each unlabelled window $w$ is scored by the mean Euclidean distance to its $k$ nearest exemplars ($k = 5$) and ranked in ascending order:

$$d_{\text{feat}}(w, c) = \frac{1}{k} \sum_{e \in \mathcal{N}_k(w, E_c)} \|z_w - z_e\|_2. \tag{5}$$

#### Medoid template construction

For behaviour $c$, each labelled window of $c$ contributes its context slice of raw three-axis acceleration, converted to magnitude $m = \sqrt{x^2 + y^2 + z^2}$, centre-cropped to $L$ samples, and z-normalised to $q$. Over the resulting set $\{q_1, \ldots, q_M\}$, the template is the medoid — the observed segment that minimises the mean distance to all others:

$$q^\star = q_{m^\star}, \qquad m^\star = \arg\min_a \frac{1}{M-1} \sum_{b \neq a} \|q_a - q_b\|_2. \tag{6}$$

For behaviours with multiple characteristic waveform shapes, a $k$-medoids variant is available; the case study uses a single medoid.

#### Waveform-based candidate ranking

The template $q^\star$ (length $L$) is slid over each window's magnitude signal $u$ (extended with surrounding context). At each position $i$ the subsequence $u_{i:i+L}$ is z-normalised to $\tilde{u}^{(i)}$, and the score is the minimum distance across positions with sufficient variance:

$$d_{\text{wave}}(w) = \min_{i\,:\,\sigma(u_{i:i+L}) \geq \theta} \left\| \tilde{u}^{(i)} - q^\star \right\|_2. \tag{7}$$

Near-constant subsequences ($\sigma < \theta$) are assigned a large sentinel value; a window with no valid position is excluded from candidates. For unit-variance vectors, $\|\tilde{u}^{(i)} - q^\star\|_2^2 = 2L(1 - \rho)$ with $\rho$ the Pearson correlation, so the ranking is equivalent to shape (correlation) matching, invariant to amplitude and offset.

#### Reciprocal-rank fusion

The feature and waveform rankings are combined by reciprocal-rank fusion (RRF), giving the final candidate ranking in descending order:

$$\mathrm{RRF}(w) = \sum_{r \in \{\text{feat,wave}\}} \frac{1}{k_0 + \mathrm{rank}_r(w)}, \qquad k_0 = 60. \tag{8}$$

A window ranked by only one method is still retained and scored using that method alone.

### Appendix S4. Agreement ratio for consistency alerts

Using Random Forest leaf co-membership, let $v_i(s)$ be the number of leaf neighbours of window $i$ carrying label $s$, summed across all trees, excluding the vote of window $i$ itself. The agreement ratio and suggested label are

$$a_i = \frac{v_i(y_i)}{\sum_s v_i(s)}, \qquad \mathrm{suggested}_i = \arg\max_s v_i(s), \tag{9}$$

where $y_i$ is the labeller's label (e.g., from `majority_label_id` when available). Isolated windows ($\sum_s v_i(s) = 0$) are assigned $a_i = 1$. Windows with $a_i < 0.5$ are flagged; if the current label is tied for the maximum vote, it is retained, otherwise, the plurality label is proposed. Independently, a window's raw-sample purity (`majority_fraction`, the fraction of its raw samples carrying the majority label) helps distinguish boundary-spanning windows from label-quality errors.

### Appendix S5. Detailed dataset information

#### Japanese macaque dataset

The Japanese macaque dataset was used for the quantitative evaluation of MOLA's annotation-support functions. Data were obtained from two Japanese macaques (*Macaca fuscata*), JM0001 and JM0002. JM0001 was a captive male housed at The University of Osaka. Data were recorded from 4–20 August 2025, with intensive video recording conducted from 4–8 August. Video was recorded using a handheld video camera, while tri-axial acceleration was recorded at 25 Hz using an Axy5 logger (TechnoSmart Europe, Rome, Italy). The logger was mounted on a collar and weighed 158 g, corresponding to 1.66% of body mass. The labelled dataset comprised ten behaviours: Resting, Walking, Running, Pirouette, JumpUp, JumpDown, SelfScratch, Chewing, Foraging, and BodyShake (Figure S1). Most evaluation experiments described in Appendix S6 used this individual. JM0002 was a free-ranging female at the Awajishima Monkey Center and was recorded from 23 March–3 April 2026. Behaviour was recorded using a handheld video camera, while tri-axial acceleration was recorded at 50 Hz using a collar-mounted Axy5 logger. The animal was cage-trapped, anaesthetised, and fitted with the collar. The logger weighed 231 g, corresponding to 3.55% of body mass. Acceleration data were downsampled to 25 Hz for the cross-individual evaluation to match the sampling rate of JM0001. JM0002 was used primarily to evaluate cross-individual prediction. Because Pirouette was not applicable to this individual and JumpUp was rarely observed, cross-individual analyses used an eight-class ethogram excluding these two behaviours (Figure S1). The total labelled durations were approximately 14 h for JM0001 and 11 h for JM0002. The public demonstration dataset from JM0002 contains approximately 3.8 min of video and 16 min of accelerometer data and is provided to demonstrate the annotation-support functions of MOLA and bl-toolkit.

#### Streaked shearwater dataset

The streaked shearwater dataset was used to demonstrate MOLA’s multimodal visualisation of synchronised video, GPS, accelerometry, and depth data. Data were collected from two streaked shearwaters (*Calonectris leucomelas*; SS0000 and SS0005) breeding on Awashima Island, Niigata, Japan, from 3–19 September 2025. Custom-made data loggers, similar to those described by Otsuka et al. [1], were attached to the back feathers using Tesa tape and subsequently recovered. The loggers weighed 21.69 and 22.30 g for SS0000 and SS0005, respectively, corresponding to 4.34% and 3.98% of body mass. The public demonstration dataset contains approximately 10 min of video, consisting of ten approximately 1-min clips, together with 35 min of tri-axial acceleration sampled at 25 Hz, depth sampled at 1 Hz, and corresponding GPS data.

#### Sika deer dataset

The sika deer dataset was used to demonstrate MOLA’s synchronised multi-camera functionality. Data were collected from one Hokkaido sika deer (*Cervus nippon yesoensis*; SK0003; captive-born male, born in 2011) at the Okhotsk Campus of Tokyo University of Agriculture, Abashiri, Hokkaido, Japan, from 15–31 October 2025. Behaviour was recorded from 15–18 October using two video cameras. A 189-g collar containing an Axy5 accelerometer sampling at 100 Hz was fitted without anaesthesia while the deer was being fed; the collar corresponded to 0.27% of estimated body mass. The public demonstration dataset contains approximately 94 s of video, comprising two simultaneous camera clips of 51 and 43 s, together with approximately 8 min of accelerometer data.

#### Ethical approval and permits

Animal capture, logger attachment, and data collection followed the relevant institutional animal-care guidelines and national regulations. For the Japanese macaques, the experimental procedures were approved by the Animal Experimentation Committee of the Graduate School of Human Sciences, The University of Osaka (Approval No. R6-15-1). For the streaked shearwaters, permission for fieldwork and data collection was obtained from Awashimaura Village Office, Niigata Prefecture, Japan. The experimental procedures were approved by the Animal Experimental Committee of Nagoya University (Approval No. V250001-002). For the sika deer, the experimental procedures were approved by the Institutional Animal Care and Use Committee of Azabu University (Approval No. 251030-4).

### Appendix S6. Detailed evaluation of the HITL workflow

We evaluated the three annotation-support functions incorporated into the MOLA workflow—prediction assist, candidate retrieval, and consistency alerts—using retrospective simulation experiments on the Japanese macaque dataset. These experiments were designed to examine how each function could support behavioural annotation as labelled data accumulated, rather than to benchmark a new behaviour-classification algorithm. Unless otherwise stated, analyses used JM0001. Full dataset information is provided in Appendix S5.

### Prediction assist

#### Within-individual simulation

To evaluate prediction assist, we simulated an iterative annotation workflow in which progressively larger fractions of the labelled JM0001 dataset were used as the available training labels. At each iteration, a Random Forest classifier was trained using the currently available labels and applied to the remaining data. The sensor data were segmented into 1-s windows, and the feature extraction and classification procedure described in the main text was applied. Prediction performance was evaluated using macro-F1 and weighted-F1. We additionally calculated two acceptance-based metrics. The time acceptance rate represents the fraction of 1-s windows for which the predicted label matched the ground-truth label; because all windows have equal duration, this equals the proportion of the total recording time for which predictions could be accepted without correction. For the span-level acceptance rate, consecutive windows sharing the same predicted label were merged into predicted spans. A predicted span was counted as accepted only when the ground-truth label matched the predicted label for every window within that span. The span-level acceptance rate was then calculated as the proportion of predicted spans that could be accepted without correction. Predicted span boundaries were not required to coincide with ground-truth behavioural boundaries. The labelled fractions evaluated were 10%, 25%, 50%, and 75%. With only 10% of the data treated as labelled, macro-F1 was approximately 0.60 and the time acceptance rate was 0.74. At a labelled fraction of 75%, macro-F1 increased to approximately 0.71 and the time acceptance rate to 0.78 (Figure S2). Prediction performance differed markedly among behaviours. Several common and relatively easy-to-classify behaviours reached useful prediction accuracy with comparatively little labelled data and showed only modest subsequent improvement. In contrast, rarer or more difficult behaviours continued to improve as more labels accumulated. Consequently, later improvements in macro-F1 were driven mainly by gains in these less well represented behaviours. These results indicate that prediction assist can become useful early in the annotation process for several common behaviours, while continued manual annotation remains important for improving predictions of rarer or more difficult behaviours.

#### Effect of HMM-based temporal smoothing

We additionally evaluated temporal smoothing of the Random Forest predictions using hidden Markov model (HMM)-based Viterbi decoding as described in Appendix S2. HMM/Viterbi smoothing slightly improved time and span-level acceptance under some conditions, but reduced macro-F1 overall (Figures S3 and S4). Inspection of the resulting prediction sequences indicated that smoothing tended to merge short bouts of rare behaviours into surrounding majority behaviours. This reduced fragmentation of the prediction sequence but could also remove brief, correctly predicted behavioural events. Similar effects have also been reported in a recent study of post-processing [3]. Because preserving short and relatively rare behaviours is important in this annotation context, unsmoothed Random Forest predictions were therefore used as the default in the remaining analyses. Conversely, when the primary goal is to maximise span-level acceptance for longer-duration majority behaviours, temporal smoothing may still be beneficial.

#### Cross-individual prediction

We next evaluated whether labelled data from one individual could support behavioural prediction for another individual. Cross-individual analyses used JM0001 and JM0002 and the eight-class ethogram described in Appendix S5 (see also Figure S1). Models trained exclusively on the source individual showed limited overall transfer between the captive and free-ranging individuals (Figure S5). Nevertheless, some common behaviours transferred more successfully than others. In particular, Walking was predicted relatively robustly in both transfer directions, whereas Resting transferred particularly well when JM0001 was used as the source and JM0002 as the target. When considering Resting and Walking alone, two-class macro-F1 ranged from approximately 0.54 to 0.86 across transfer directions. Because JM0001 and JM0002 also differed in recording environment and behavioural context, the observed transfer limitations may reflect not only individual differences but also broader differences between datasets. We then simulated an annotation workflow in which labels from the target individual were progressively added to the training set. Prediction performance increased as target-individual labels accumulated. Thus, although cross-individual predictions alone were insufficient for reliable full-ethogram annotation, previously labelled individuals could provide an initial model that was progressively adapted as annotations became available for the new individual. This setting closely reflects a practical annotation workflow, in which labels from the target individual accumulate gradually over time. Even when initial cross-individual accuracy is limited, starting from a model trained on another individual may still be useful for relatively easy and common behaviours, reducing the amount of annotation that must be performed entirely from scratch.

#### Annotation-drift check

In the within-individual prediction assist evaluation, the model was trained on the first $f\%$ of the recording and used to predict the remaining data. Because annotation practice may change over time—for example, as behaviour definitions become more consistent—this forward split could yield slightly optimistic performance estimates. To examine this possibility, we placed a contiguous labelled block of size $f$ at different positions across the recording, from the earliest portion (“forward”, anchor 0) to the latest portion (“reverse”, anchor 1), and predicted the remaining data, for $f \in \{10, 25, 50, 75\}\%$ (Random Forest, no smoothing; JM0001). If temporal changes in annotation systematically favoured the forward split, performance should be higher when training on the early portion and predicting the later portion than in the reverse direction. Weighted-F1, which is dominated by common behaviours, varied little with block position for $f \geq 25\%$ (spread $\leq 0.08$ across anchors), with a larger spread only at $f = 10\%$ (0.19). Forward and reverse splits showed no systematic difference in weighted-F1 ($\max|\Delta| = 0.18$, at $f = 10\%$) (Figure S6). In contrast, macro-F1, which gives equal weight to each class, was consistently higher for the forward than the reverse split. The difference was small for $f \geq 25\%$ ($\leq 0.07$) and larger at $f = 10\%$ (0.17). Because this pattern was evident in macro-F1 but not weighted-F1, the effect appears to be concentrated in rarer behaviours. Possible explanations include greater consistency of later labels, differences in the representativeness of early and late training blocks, or temporal changes in rare-class composition. Our analysis does not distinguish among these possibilities. Nevertheless, the effect was small ($\leq 0.07$ for $f \geq 25\%$) and is unlikely to materially affect our conclusions. The within-individual forward estimate may therefore be slightly optimistic for rare classes. Importantly, macro-F1 increased with labelled fraction across block positions, including the reverse split, indicating that the observed improvement was not solely attributable to the forward-split bias.

#### Candidate retrieval

We evaluated candidate retrieval separately for each target behaviour. A subset of the labelled instances of each target behaviour was used as seed examples, while the remaining data were treated as unlabelled candidates. Candidates were ranked using the feature-based and waveform-based retrieval approaches described in Appendix S3, as well as a fused ranking combining the two. For the feature-based approach, similarity was determined in standardised feature space. The waveform-based approach used similarity in acceleration-magnitude waveform shape, and the two rankings were combined using reciprocal-rank fusion. The evaluation therefore focused on whether unlabelled instances of the target behaviour were ranked near the top of the candidate list presented to a labeller. We evaluated seed fractions of 10%, 25%, and 50% and calculated precision and recall among the top-$k$ ranked candidates, with $k \in \{10, 25, 50, 100\}$. These metrics approximate a practical annotation setting in which a labeller inspects only the highest-ranked candidate locations rather than scanning the complete recording sequentially. Retrieval performance differed considerably among behaviours (Figures S7 and S8). The fused ranking was generally the most stable across behaviours, although no single approach performed best under all conditions. Rare behaviours, such as JumpUp and JumpDown, were retrieved with high precision, whereas Running remained comparatively difficult. For example, with a 10% seed fraction, the fused ranking achieved 98% precision among the top 50 candidates for JumpUp and 58% precision for JumpDown. These results suggest that candidate retrieval can substantially reduce the amount of sequential inspection required to locate additional examples of some rare behaviours. Its effectiveness, however, depends on whether the target behaviour is sufficiently distinctive in the sensor-derived feature space or in its acceleration-magnitude waveform shape. Effectiveness is also limited for the rarest behaviours because few labelled examples are available to seed the similarity search and few true instances remain to be recovered. For a behaviour with only $n$ true instances in the search window, precision among the top $k$ candidates cannot exceed $n/k$. Running, the rarest behaviour considered, was correspondingly the hardest to retrieve.

#### Consistency alerts

We evaluated consistency alerts as an aid for identifying potentially erroneous behavioural labels. Synthetic errors were introduced into the JM0001 annotations, and the resulting alert rankings were used to test whether the deliberately altered labels were prioritised for review. Errors were introduced at the whole-bout level. We considered both substitutions between behaviours that were relatively well separated by the classifier (“distinct” class pairs; Resting–Running, Pirouette–Chewing, and Resting–Pirouette) and substitutions between behaviours that the classifier itself frequently confused (“confusable” pairs; Chewing–Foraging and Chewing–Resting). This allowed us to examine how error-detection performance depended on the separability of the relevant behaviours. Consistency alerts were calculated using the Random Forest leaf-neighbour approach described in Appendix S4. Flagged locations were ranked by their consistency score (i.e., agreement ratio), and detection performance was evaluated as a function of a review budget $K$, representing the number of highest-ranked locations inspected by a labeller. The evaluated review budgets were $K \in \{10, 25, 50, 100, 200, 500\}$. Reviewing the top 100 flagged locations recovered approximately half to nearly all of the injected errors when the behaviours involved were well separated by the classifier, but substantially fewer when the classifier itself tended to confuse those behaviours (Figure S9). Precision was comparatively low because a number of correctly labelled windows were also flagged for review. Error recovery was highest when the incorrect label involved behaviours that were otherwise well separated by the classifier. In contrast, errors between behaviours that the classifier itself frequently confused were substantially more difficult to identify (Figures S9 and S10). Thus, consistency alerts are most appropriately interpreted as a prioritisation mechanism for manual quality control rather than as an automatic error detector. Their performance is inherently constrained when the underlying classification model cannot distinguish the behaviours involved in a potential annotation error.

### Supplementary Figures

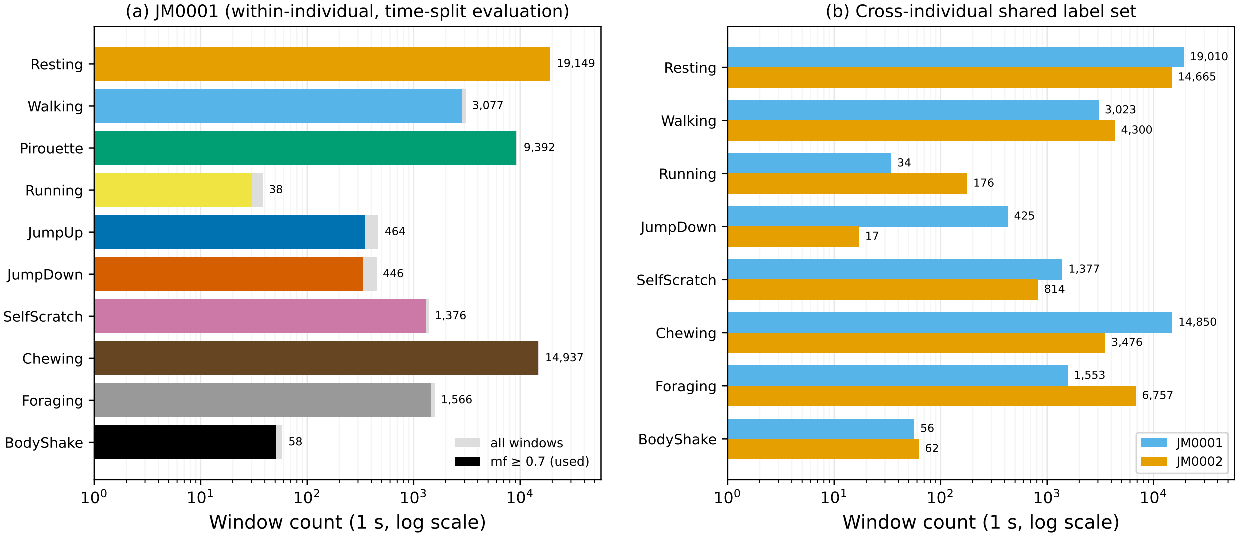

**Figure S1:** Labelled dataset composition: per-behaviour window counts (log scale) for (a) JM0001 (within-individual set) and (b) the shared label set (behaviours common to JM0001 and JM0002).

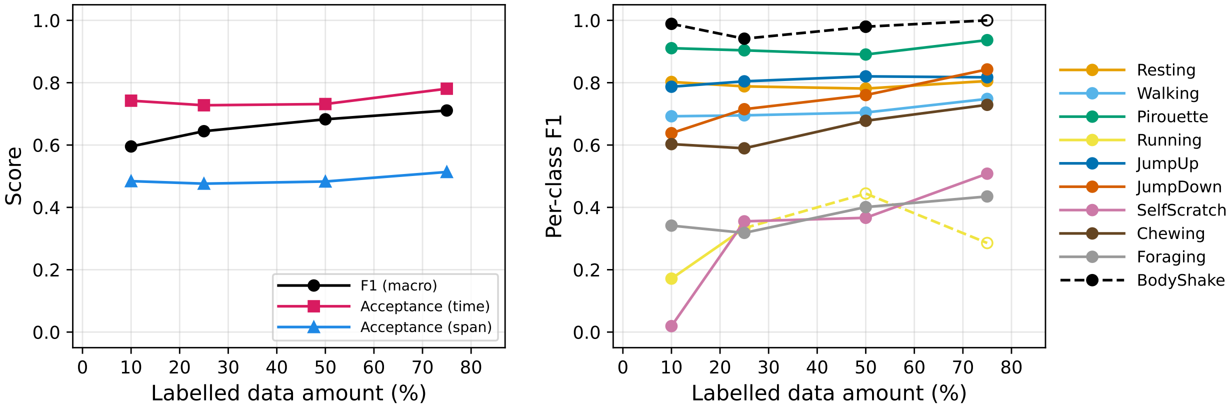

**Figure S2:** Within-individual prediction assist (JM0001): overall and per-class F1 with time and span-level acceptance, across labelled fractions (10, 25, 50, and 75%).

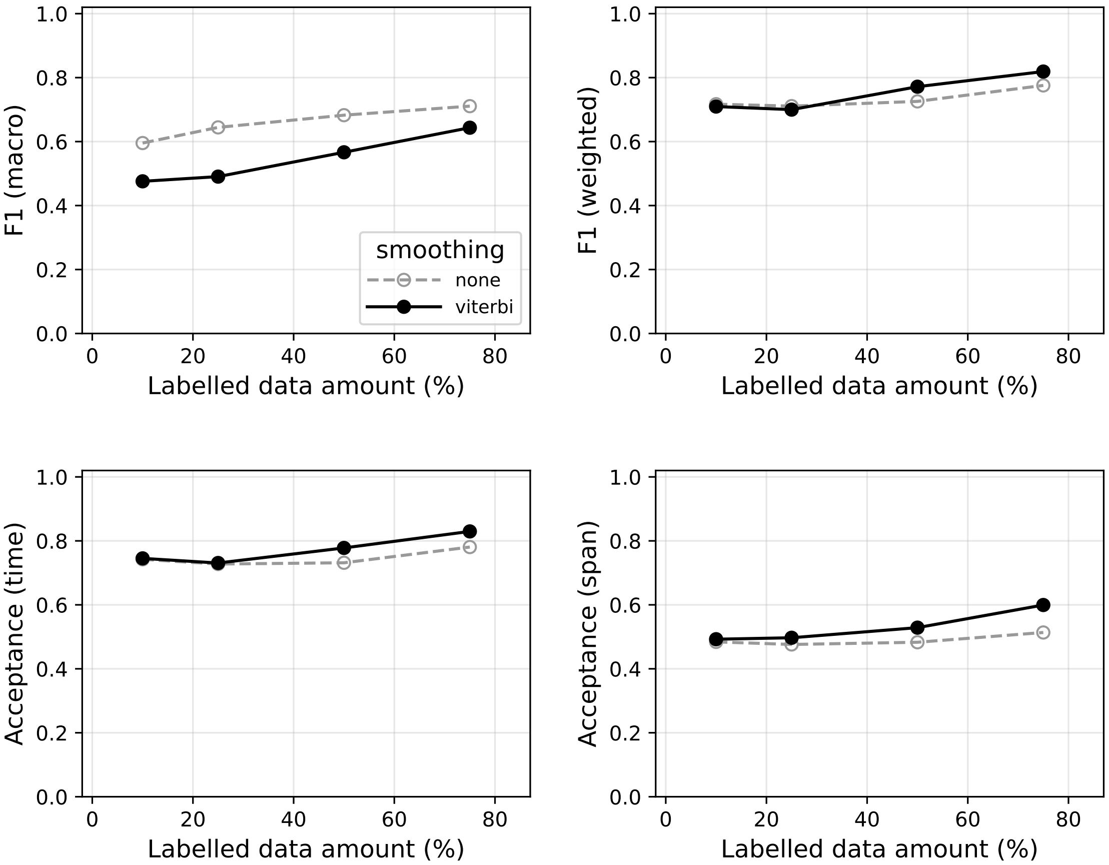

**Figure S3:** Effect of HMM/Viterbi smoothing on within-individual prediction assist (JM0001): macro-F1, weighted-F1, per-second and per-span acceptance for unsmoothed and Viterbi predictions across labelled fractions.

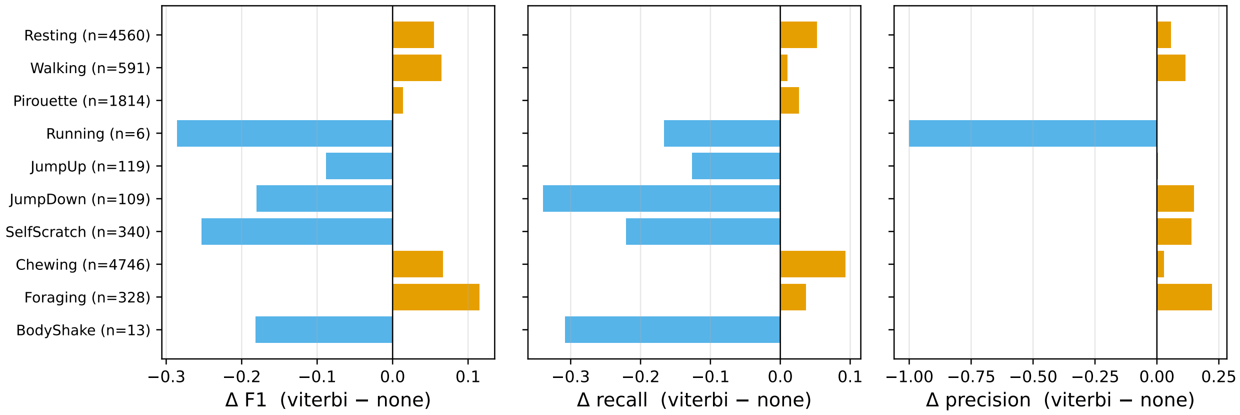

**Figure S4:** Per-class effect of Viterbi smoothing at the 75%-labelled fraction (Viterbi smoothed minus unsmoothed; orange = improved, skyblue = degraded).

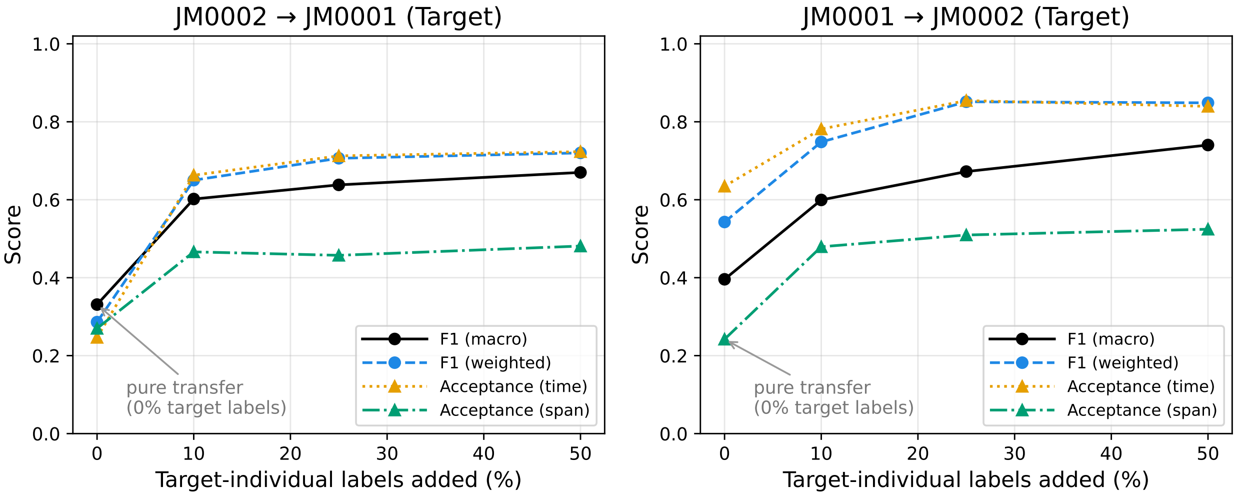

**Figure S5:** Cross-individual prediction assist (leave-one-individual-out between JM0001 and JM0002) as target labels are added, evaluated on the shared label set.

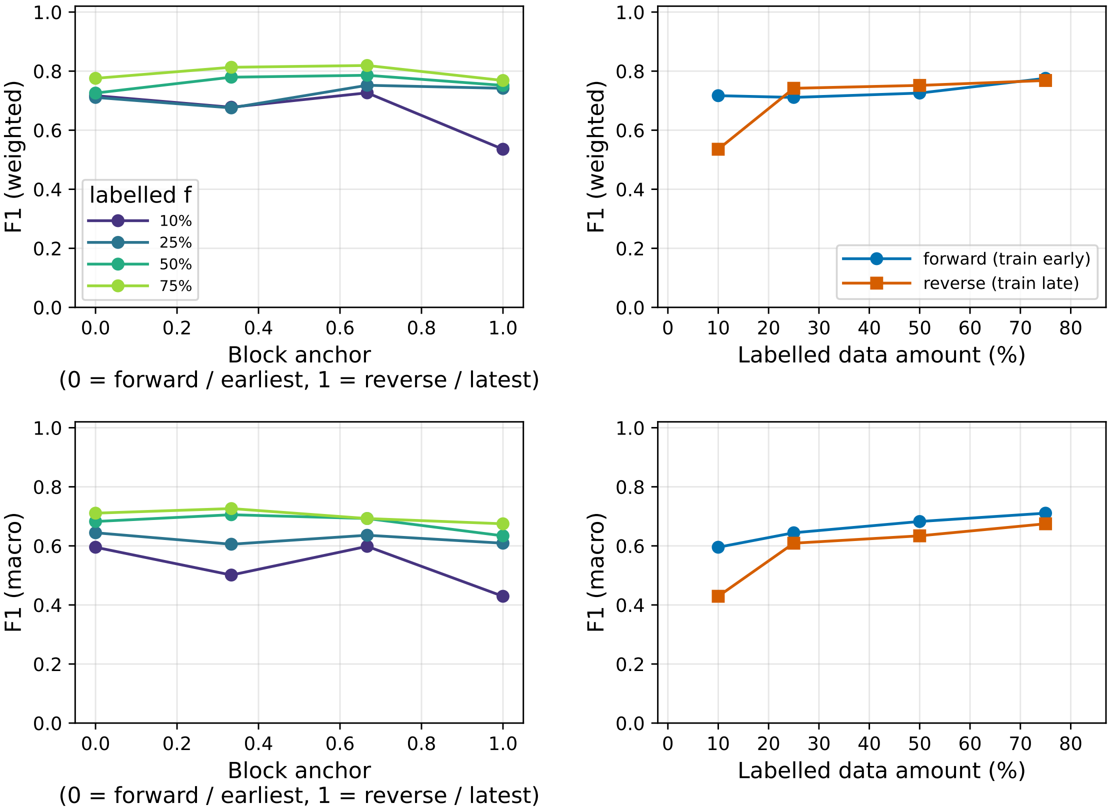

**Figure S6:** Annotation-drift check (JM0001): macro-F1 and weighted-F1 when the labelled block is taken from the earliest vs latest part of the record, across labelled fractions.

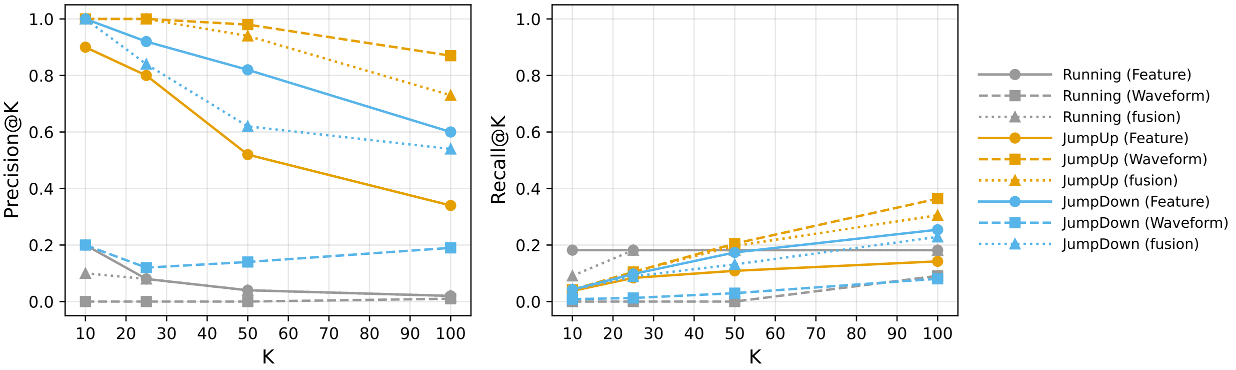

**Figure S7:** Rare-behaviour candidate retrieval (JM0001): precision and recall@K for feature-space k-NN, waveform-template retrieval, and their fusion.

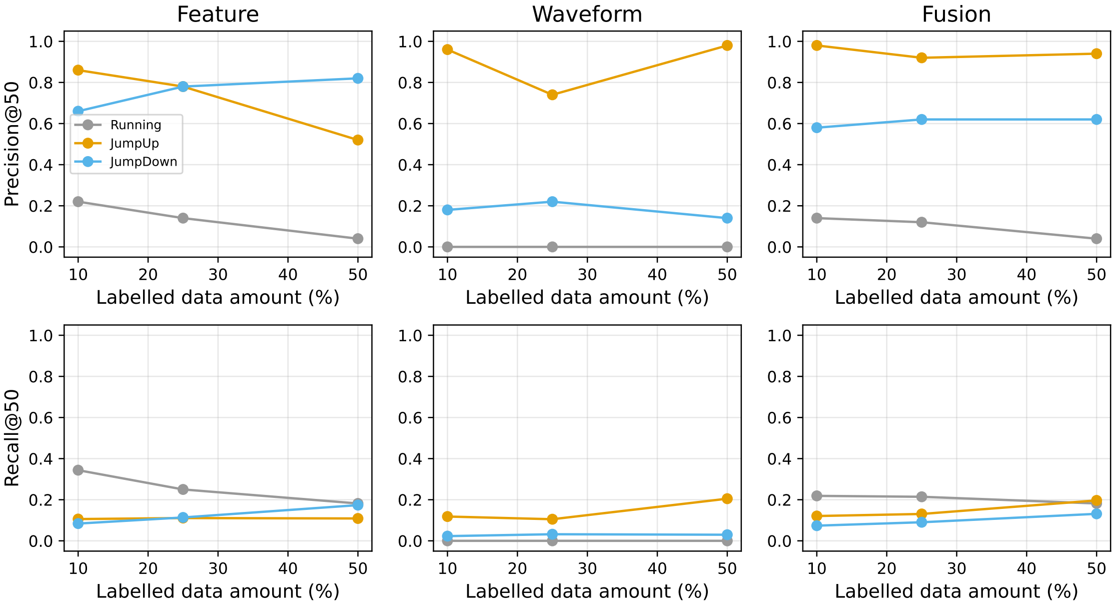

**Figure S8:** Sensitivity of candidate retrieval to the labelled-seed amount (JM0001): precision and recall@K across seed fractions.

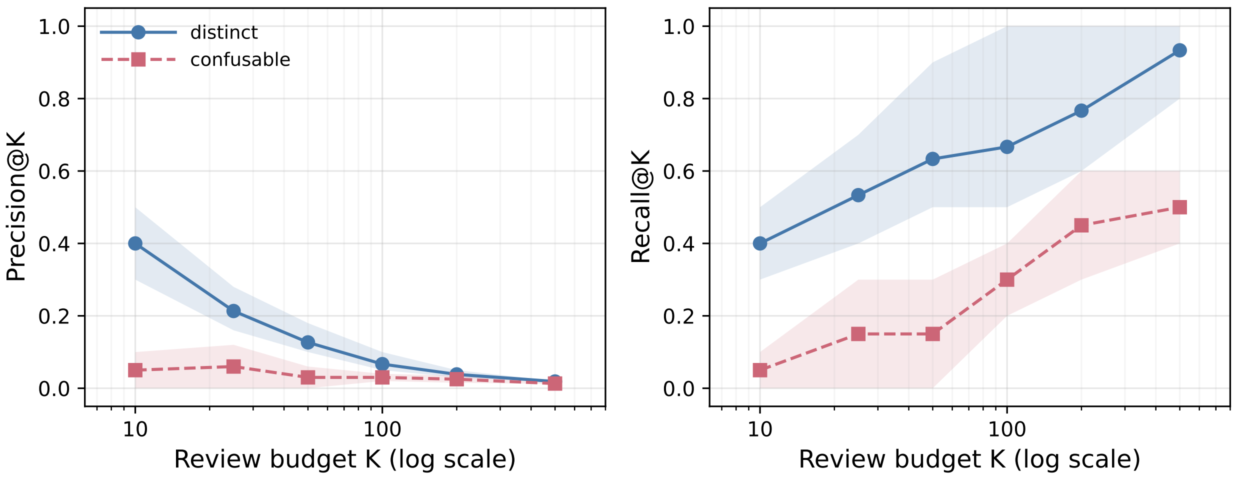

**Figure S9:** Detection of mislabelled bouts using consistency alerts (JM0001): precision and recall of flagged bouts across review budgets (K). ”Distinct” pairs are behaviours the model separates well (Resting–Running, Pirouette–Chewing, Resting–Pirouette); ”confusable” pairs are those the model itself tends to confuse (Chewing–Foraging, Chewing–Resting). Lines show the mean across pairs; shaded bands the min–max range. Review budget K on a natural-log scale.

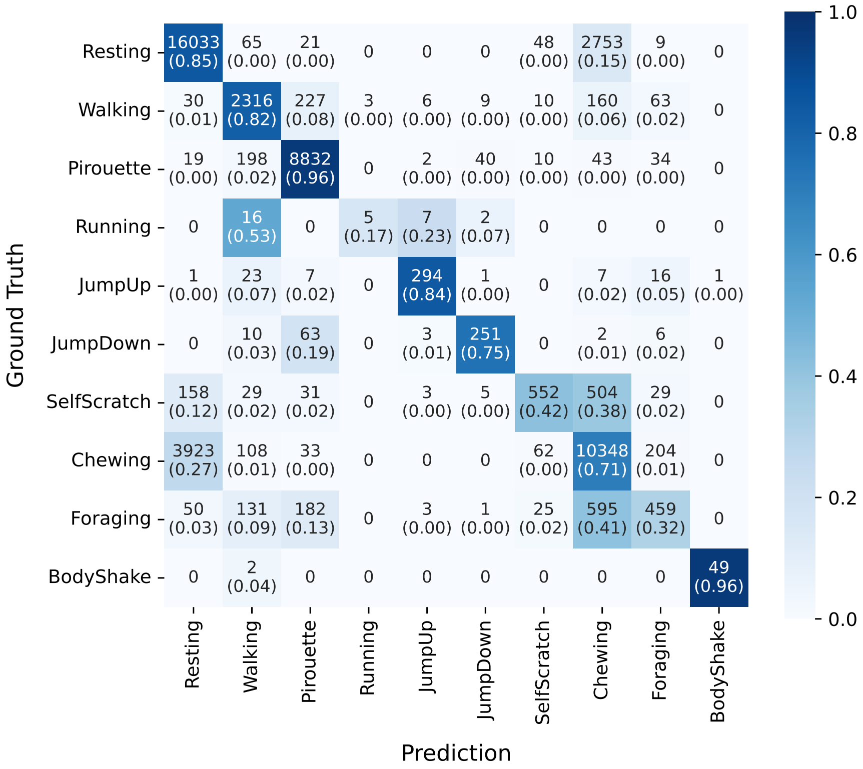

**Figure S10:** Within-individual confusion matrix (JM0001, captive male). Pooled out-of-fold predictions from leave-one-day-out CV (5 folds) of the fixed default Random Forest (100 trees, unlimited depth, no class weighting; 1-s, 25-Hz windows; no smoothing; 10-class within-individual set). Rows are recall-normalised (count and row fraction shown; diagonal = per-class recall). Off-diagonal mass marks confusable behaviours (e.g., Chewing/Foraging, Chewing/Resting) — the ”confusable” pairs in Figure S9.
